# An immune-competent 3D vascular microphysiological model for preclinical assessment of drug-induced vascular injury

**DOI:** 10.64898/2026.12.21.775893

**Authors:** Eric Wang, Cris Kamperschroer, Karissa Adkins, Piyush Bajaj, Dheeraj Soni

## Abstract

Drug-induced vascular injury (DIVI) is a safety liability for small-molecule and biologic therapeutics. A subset of agents causes immune-mediated DIVI (iDIVI) by activating circulating immune cells, an injury that endothelial monocultures, 2D monolayers and static Transwell® cocultures are poorly suited to detect. Existing *in vitro* and *in vivo* platforms are limited by physiological fidelity, throughput or ethical feasibility, which motivates human-relevant new approach methodologies (NAMs). Here, the OrganoPlate® 3-Lane 64, a perfused three-dimensional (3D) microphysiological platform with gravity-driven, bidirectional flow, was adapted to combine a human endothelial tubule with peripheral blood mononuclear cells (PBMCs). Unlike static systems, the membrane-free, glass-bottom 64-chip format combined plate-level throughput with real-time trans-endothelial electrical resistance (TEER) monitoring, high-content imaging of endothelial activation and PBMC adhesion, and cytokine measurements in the same chips. R848, a TLR7/8 agonist, reduced TEER, altered endothelial morphology, increased ICAM-1 fluorescence intensity and elevated proinflammatory cytokines, responses that were largely absent in endothelial-only chips although these responded to direct cytokine stimulation. Barrier loss occurred at lower R848 concentrations than in Transwell® cocultures. A panel of small molecules and biologics associated with vasculitis in clinical reports showed both direct and PBMC-dependent effects on barrier function. Daclizumab, an anti-IL-2Rα antibody withdrawn in 2018 after immune-mediated adverse events, caused concentration- and PBMC-dependent endothelial injury below reported clinical peak serum levels, an effect that endothelial-only chips did not detect. Inhibition of the nodal inflammatory kinase TAK1 attenuated daclizumab-induced TEER loss, cytokine release, ICAM-1 fluorescence intensity, morphological change and PBMC adhesion, showing that the model can interrogate mechanism. These findings provide proof of concept for a human, immune-competent NAM that detects iDIVI missed by endothelial monocultures and with greater sensitivity than Transwell® cocultures. Used as an early filter in preclinical safety assessment, this model could flag immune-mediated vascular liabilities before animal studies, focus *in vivo* testing on the compounds that need it and help reduce animal use.

## Introduction

Drug-induced vascular injury (DIVI), referring to damage to blood vessels caused by drugs, is a toxicity that can arise with various drug classes, including small molecules and biologics^1^. Vascular injury, characterized by endothelial damage, inflammation, thrombosis, and vascular weakening, can lead to serious clinical complications^2^, underscoring the need for robust preclinical tools to identify DIVI liability before compounds advance in development. DIVI can arise via multiple mechanisms, with some compounds acting indirectly through immune pathways resulting in immune-mediated drug-induced vascular injury (iDIVI). In these cases, drugs may directly activate immune cells, as exemplified by the cytokine release triggered by the superagonist anti-CD28 antibody TGN1412^3^, or form anti-drug antibody (ADA) complexes that trigger vascular inflammation^4^. Approximately 90% of drug candidates fail during clinical development^5^, and safety is a major cause of attrition^6^. DIVI is a recognized nonclinical safety concern for which translatable biomarkers remain limited^7^. An industry survey estimated that approximately 2.5% of a typical pharmaceutical company’s preclinical portfolio is affected by DIVI-related safety concerns, leading to significant delays or project termination^8^. For such projects, early identification of DIVI risk could improve the safety of clinical trial participants while reducing delays and costs.

Preclinical assessment of iDIVI traditionally combines *in vivo* and *in vitro* models to predict clinical outcomes^7,9,10^. *In vitro* models range from simple monocultures that enable high-throughput testing to more complex coculture models embedded in extracellular matrices or separated by porous membranes, which more closely approximate human physiology^11^. Static 2D monolayers and Transwell® cocultures lack the three-dimensional architecture, matrix interface and shear stress of vessels, are largely limited to endpoint TEER because the porous membrane impedes imaging, and, as endothelial monocultures, omit the immune cells that drive iDIVI. *In vivo* animal models are often considered the gold standard for preclinical testing, as they capture complex phenomena that *in vitro* models fail to capture. Nevertheless, rodents differ from humans in immunologic, metabolic and size-related respects^12–15^. Larger mammals typically offer closer approximations to human biology but species differences and ethical constraints persist^16,17^, and regulatory initiatives, including the US FDA Modernization Act 2.0^18^ and the FDA’s 2025 roadmap to reduce animal testing for monoclonal antibodies and other drugs^19^, now support limiting animal testing where feasible. Effort has therefore been directed toward new approach methodologies (NAMs) that improve models of iDIVI and reduce reliance on animal models.

As an advancement for *in vitro* models, the use of microphysiological systems (MPS) has allowed closer approximations to human physiology^20–23^. By combining primary human cells, extracellular matrices, and shear stress from perfusion, more advanced models of vasculature can be developed *in vitro*, with enhanced ability for accurate spatiotemporal measurements and quick responses to stimuli^24–26^. Historically MPS suffered from low throughput but newer commercially available platforms based on standard 384-well plate layouts achieve higher throughput^27–29^. Along with this, mass-manufactured MPS have moved away from polydimethylsiloxane, mitigating concerns surrounding absorption of hydrophobic molecules^30^. In conjunction with primary human endothelial and immune cells, these systems could enable modeling of iDIVI at a throughput suitable for compound testing.

Prior vascular MPS have incorporated immune components to model endothelial inflammation^31,32^ or assessed drug-induced vascular injury without a PBMC-mediated immune component^33,34^. Few have been applied to preclinical safety assessment of iDIVI. To address this gap, this study presents a perfused three-dimensional (3D) vascular coculture model of endothelial cells and peripheral blood mononuclear cells (PBMCs), built on the commercially available OrganoPlate® 3-Lane 64 (Mimetas)^29,31^. The membrane-free, glass-bottom format under gravity-driven, bidirectional flow supports real-time trans-endothelial electrical resistance (TEER) monitoring and high-content imaging in the same chips^31^ while maintaining throughput for preclinical compound testing. The model was initially characterized with immune stimuli, principally the TLR7/8 agonist R848^35–37^, with lipopolysaccharide (LPS) as a comparator. It was then used to test a panel of commercially available small molecules and biologics associated with vasculitis in clinical reports. From this panel, daclizumab, a withdrawn biologic, was identified as an inducer of immune-dependent vascular injury and selected for concentration-response characterization. Pharmacological inhibition of the kinase TAK1 then enabled mechanistic interrogation of this response. Together, these tool compounds illustrate how the model could support early identification and mechanistic evaluation of iDIVI in preclinical safety assessment.

## Materials and Methods

### Cell culture and reagents

Human umbilical vein-derived endothelial cells (HUVECs) were purchased from ATCC (PCS-100-010) and expanded in Endothelial Cell Growth Medium-2 (EGM^®^-2; Lonza, CC-3162) supplemented with 10% heat inactivated fetal bovine serum (FBS) (Gibco, A5669502) and penicillin-streptomycin (Gibco, 15140122), grown on collagen-I coated T-75 flasks (Corning, 356485). These cells were expanded and cryopreserved at passage 3 for further use. Prior to experiments, the cells were thawed and used between passage 5-7.

Peripheral blood derived mononuclear cells (PBMCs) were purchased frozen from STEMCELL Technologies (70025.1) from de-identified healthy donors with informed consent obtained by the vendor. These cells were thawed directly prior to use into Roswell Park Memorial Institute (RPMI) 1640 supplemented with 10% heat inactivated FBS (Gibco, A5669502) and penicillin-streptomycin (Gibco, 15140122). Four independent donors were used for each experiment. All cells were cultured in a humidified chamber at 37°C at 5% CO_2_.

### OrganoPlate® setup

OrganoPlate® 3-lane 64 plates were purchased from Mimetas B.V. (6405-400-B). To seed the extracellular matrix in the gel channel, a 4 mg/mL collagen solution was prepared using 5 mg/mL stock Cultrex™ rat tail collagen I (R&D Systems, 3447-020-01), 1 M HEPES (ThermoFisher, 15630-122), and 37 g/L sodium bicarbonate (Sigma, S5761) in sterile water adjusted to pH 9.5 at a final component ratio of 8:1:1, respectively. Using a digital repeater pipette, 1.9 µL of the chilled collagen solution was added to each gel inlet, then the plate was placed in a 37°C incubator to allow the gel to polymerize for 15 minutes. Channels were then coated with 25 µL of 1% gelatin solution (Sigma, G1393) in phosphate buffered saline (Gibco, 10010031), added to the right inlet port for 45 minutes. Gelatin solution was then aspirated and 2 µL of a 1.0×10^7^ HUVECs/mL single-cell suspension in HUVEC-ABM were added to the right outlet port, allowing surface tension to pull the cells into the channel. The plate was then placed on the Mimetas plate stand for 45 min to allow the HUVECs to attach onto the ECM. After this, 50 µL of Hanks’ Balanced Salt Solution (HBSS) containing calcium and magnesium (Gibco, 14025092) was added to the left channel’s inlet and outlet, along with the gel inlet port and viewing window. 50 uL of HUVEC-ABM (Mimetas, MI-OM-BVBM-01) was added to the right channel’s inlet and outlet. The plate was covered with a low evaporation lid (Beckman Coulter, 0015719) and placed on the OrganoFlow® (Mimetas, MIOFPRL), rocking every 8 minutes at a 14° angle in the incubator, which generates intermittent shear stress of 0-1.4 dyne/cm² (manufacturer’s specification). Media was changed every 2-3 days, and the plate was used for stimulation with compounds at day 7.

### PBMCs addition and drug treatment

Cryopreserved PBMCs were thawed and resuspended in HUVEC-ABM. In all chips, the HBSS in the left channel was replaced with fresh HBSS (50 µL each in the inlet and outlet). The medium in the right channel was removed before PBMC-containing medium was added. PBMCs were added to the right channel to give a final concentration of 5 × 10⁵ cells/mL in a total volume of 100 µL per chip; HUVEC-only chips received an equal volume of HUVEC-ABM.

R848 (STEMCELL Technologies, 73782) was dissolved in sterile dimethyl sulfoxide (DMSO; Bio-Techne, 3176), and research-grade daclizumab biosimilar (recombinant human IgG1, clone Hu102; Bio-Techne, MAB9927) was reconstituted in HUVEC-ABM. Other stimuli were LPS from Escherichia coli O26:B6 (ready-made solution; Sigma-Aldrich, L5543; 1 µg/mL) and recombinant human TNF-α (R&D Systems, 210-GMP) and IFN-γ (R&D Systems, 285-IF) (10 ng/mL each). Sources, solvents and concentrations of the compound panel are listed in Supp. Table 1. The TAK1 inhibitor (5Z)-7-oxozeaenol (TAK1i; Tocris Bioscience, 3604)^38^ was prepared from a 20 mM DMSO stock. All treatments were prepared in HUVEC-ABM at 10× the final concentration and added to the right channel to give a 1× final concentration in 100 µL, with the PBMC suspension volume adjusted to keep the total volume constant. TAK1i was used at a final concentration of 100 nM (0.0005% DMSO) and added to cocultures with PBMCs already present 45 min before daclizumab. Vehicle controls contained DMSO at the concentration of the corresponding treatment (highest R848 dose; TAK1i).

### Transwell® cocultures

HUVECs were seeded at 2.5 × 10⁵ cells/mL in 75 µL EGM-2 onto HTS Transwell® 96-well permeable supports (Corning, 3381) and cultured for 4 days, with the medium changed every 2 days. On day 4, the medium was replaced and PBMCs (5 × 10⁵ cells/mL) were added on top of the HUVEC layer. Treatments, including TAK1i pretreatment where applicable, were as described for the OrganoPlate® and applied for 24 h. TEER was measured with a WPI HTS system (World Precision Instruments).

### PBMC-only assay

PBMCs (5 × 10⁵ cells/mL) were seeded in 96-well round-bottom plates (Corning), pretreated with TAK1i (0.01-1,000 nM) for 45 min and stimulated with 1 µg/mL LPS for 24 h. Cells were pelleted, and the supernatants were collected for cytokine measurement by MSD.

### Trans-endothelial electrical resistance (TEER) measurements

TEER was measured using the OrganoTEER® system (Mimetas B.V.) as described previously^31^. A baseline TEER reading was recorded for every chip to confirm that barrier formation was uniform across the plate. After treatment, the OrganoTEER® 3-lane 64 electrode board was placed onto the Organoplate®, then placed on the rocker in the incubator. Readings were taken every 16 minutes for 24 hours. To analyze the data, each timepoint was normalized to each chip’s reading at 2-3 h after treatment, once temperature effects had stabilized.

### Proinflammatory cytokine measurements

Culture medium was collected from the chips at the end of the 24-hour time course (and stored at −30°C until analysis). IFN-γ, IL-1β, IL-6 and TNF-α were quantified using the V-PLEX Human Proinflammatory Panel 1 (4-Plex) kit (Meso Scale Discovery, K15052D) according to the manufacturer’s protocol. Samples were diluted 1:10 in the kit-supplied Diluent 2 and plates were read on a MESO QuickPlex (Q 60MM), and concentrations were calculated from the standard curve using MSD Discovery Workbench 4.0. Per the manufacturer, the assay’s lower limits of detection were 0.04-0.37 pg/mL across analytes; values below the LLOD were set to LLOD/2.

### Immunofluorescence staining, imaging, and image analysis

OrganoPlate® chips were fixed in 4% paraformaldehyde (Thermo 043368.9M) and diluted in PBS (Gibco, 10010031) for 15 minutes at room temperature, as described in the Organoplate® immunostaining protocol (version 3.4). In brief, to permeabilize the cells 0.3% Triton X-100 (Thermo, 85111) in PBS was applied for 10 minutes to the chips, then washed with PBS prior to blocking. Blocking was done for 2 hours at room temperature on a rocker using 5% horse serum (Gibco, 26050070 and 1% BSA (Sigma, A9576) diluted in PBS. Primary antibodies against VE-Cadherin (VE-Cad) (rabbit monoclonal, clone D87F2; Cell Signaling Technology, 2500S), ICAM-1 (mouse monoclonal IgG1, clone BBIG-I1; Bio-Techne, BBA3) and CD45 (mouse monoclonal IgG1, clone 2D1; Bio-Techne, MAB1430) were diluted 1:500 in 1% BSA in PBS and incubated overnight at 4 °C on a rocker. ICAM-1 and CD45 were stained on separate chips. Secondary antibodies (Alexa Fluor 647-conjugated chicken anti-rabbit IgG (H+L), cross-adsorbed, Invitrogen, A-21443; Alexa Fluor 594-conjugated chicken anti-mouse IgG (H+L), cross-adsorbed, Invitrogen, A-21201) were diluted 1:500 in 1% BSA in PBS. Alexa Fluor 488 phalloidin (Invitrogen, A12379; 1:500) and DAPI (Thermo Fisher Scientific, 62248; 1:1000) were added to the same solution to label F-actin and nuclei, respectively. The staining solution was added to the chips and incubated for 1 h at room temperature in the dark. Chips were then washed 3x with PBS before imaging.

Images were acquired on an ImageXpress Confocal HT.ai (Molecular Devices) using 4× and 40× objectives; fluorescence channels are shown in pseudocolor. ICAM-1 fluorescence intensity and endothelial cell elongation were quantified in IN Carta (Molecular Devices). Individual cells were segmented using the pretrained cell.d model in the SINAP module, based on the VE-Cad signal. For each segmented cell, elongation was calculated as the ratio of the major to minor axis (dimensionless; 1 = circular, higher values = more elongated), and ICAM-1 expression as the mean fluorescence intensity (MFI; arbitrary units). Per-cell values were averaged to give one value per chip. ICAM-1 intensity is reported as fold change relative to the vehicle control of the same culture condition To quantify adhesion of PBMCs, the CD45 channel was thresholded in ImageJ to generate a binary image, and individual CD45⁺ cells were counted using the Analyze Particles function, which counts discrete objects in the binary image.

### Data and statistical analyses

Data are presented as mean ± s.e.m. Statistical analyses and graphing were performed using GraphPad Prism version 10.6.0. Each chip was treated as one experimental unit; chips were run as technical replicates (three per condition) for each of four PBMC donors. Comparisons across more than two groups used one-way or two-way ANOVA with multiple-comparisons tests, as specified in the figure legends. Adjusted *p* < 0.05 was considered significant.

## Results

### A perfused 3D endothelial-PBMC coculture model detects immune-mediated vascular responses

To establish a three-dimensional (3D) vascular model, the commercially available OrganoPlate® 3-Lane 64 (Mimetas) was used. The platform has been used by other groups for a variety of cell types given the chips’ flexibility and throughput^28,29,31,39,40^. In brief, the OrganoPlate® is based on a standard 384-well plate layout, with a center channel flanked by outer channels and separated from them by phase guides^28^ (**Fig 1A**). This allows an extracellular matrix (ECM) to be loaded in the center channel without a membrane. A type-1 collagen hydrogel was used as the ECM, followed by seeding of human umbilical vein-derived endothelial cells (HUVECs) to form a lumenized endothelial tubule (**Fig 1B**). The plate was then placed on the OrganoFlow®, an interval rocker that generates shear stress through bidirectional, gravity-driven flow. Media changes were performed every 2-3 days. On day 7, peripheral blood-derived mononuclear cells (PBMCs) were added to the media channel at a concentration of 500,000 cells/mL and treated for 24 hours. TEER was measured every 16 min in real time with the OrganoTEER® instrument while the plate remained in the incubator on the rocker^31^. Culture medium was collected at the end of the treatment. The plate was then fixed, allowing for imaging-based assays (**Fig 1C**).

**Figure 1:**
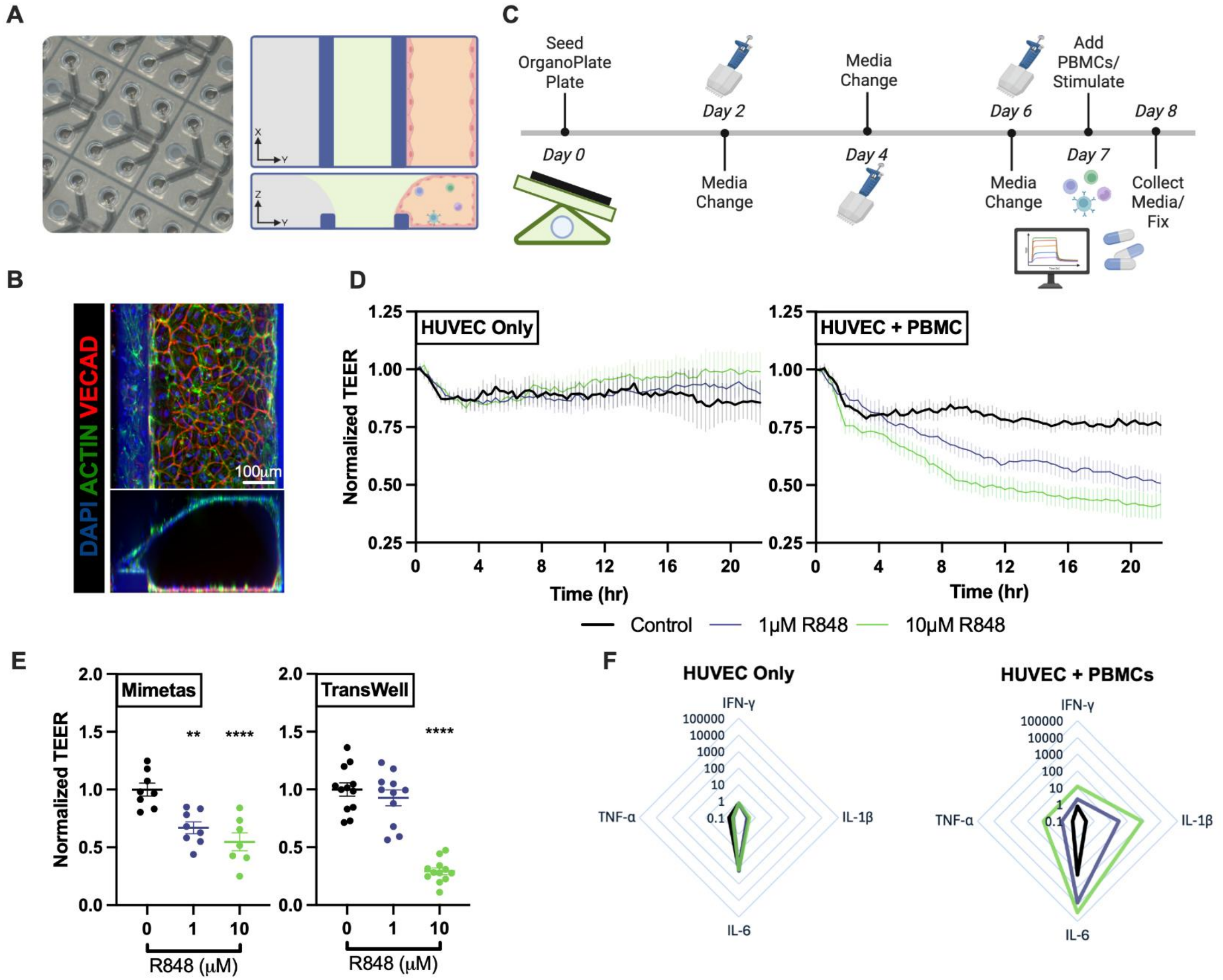
A perfused 3D vascular microphysiological platform detects immune-dependent endothelial injury. **A**, OrganoPlate® 3-Lane 64 (384-well format, 64 chips) and schematic of a chip showing the HUVEC tubule in the perfusion channel, the collagen I gel in the central channel and PBMCs added to the tubule lumen, with an orthogonal view. **B**, Confocal image and orthogonal view of a HUVEC tubule showing a lumenized structure (F-actin, green; VE-Cad, red; nuclei, blue; scale bar, 100 µm). **C**, Experimental timeline. HUVECs were seeded on day 0 and cultured under gravity-driven, bidirectional flow for 7 days. On day 7, PBMCs and R848 or vehicle were added. TEER was recorded every 16 min for 24 h, culture medium was collected at 24 h and chips were then fixed for imaging. **D**, TEER normalized to each chip’s baseline for HUVEC-only and HUVEC + PBMC chips treated with vehicle, 1 µM or 10 µM R848 for 24 h. **E**, Normalized TEER at 24 h after R848 in the OrganoPlate® and in Transwell® cocultures. **F**, IFN-γ, IL-1β, IL-6 and TNF-α in culture medium at 24 h, measured by MSD immunoassay. Each point represents one chip, with n = 8 chips per condition in **D** and **F** and n = 8 (OrganoPlate®) and 12 (Transwell®) in **E**, from 2 independent experiments with PBMCs from four donors. Data are mean ± SEM. Statistical significance was assessed by ordinary one-way ANOVA with Dunnett’s multiple comparisons test against the vehicle control within each condition. \*\**p* < 0.01, \*\*\*\**p* < 0.0001

R848 (resiquimod), a synthetic imidazoquinoline agonist of the endosomal Toll-like receptors TLR7 and TLR8, was used to test whether the system detects immune stimulation. R848 activates MyD88-dependent signaling in monocytes, dendritic cells and other TLR7/8-expressing immune cells and induces cytokines such as TNF-α, IL-1β and IL-6, which can activate the endothelium^31,35–37,41–45^. R848 was therefore expected to act on the barrier indirectly, through PBMC-derived signals. R848 was applied at 1 and 10 µM. In endothelial monoculture, normalized TEER at the end of the 24 h stimulation was similar in vehicle control (0.86 ± 0.10, mean ± s.e.m.), 1 µM (0.89 ± 0.06) and 10 µM R848 (0.98 ± 0.08). In the coculture with PBMCs, normalized TEER decreased from 0.76 ± 0.12 (vehicle) to 0.51 ± 0.11 with 1 µM and 0.41 ± 0.06 with 10 µM R848 (**Fig. 1D**). Endothelial-only chips remained responsive to direct stimulation, as TNF-α and IFN-γ reduced TEER, in agreement with published findings in this platform^31^, whereas LPS (**Supp Fig. 1A**) and R848 (**Fig. 1D**) reduced TEER only in the presence of PBMCs. In Transwell® cocultures, TEER decreased only at 10 µM R848, whereas in the OrganoPlate® it decreased already at 1 µM (**Fig. 1E**). LPS and TNF-α + IFN-γ also raised cytokine levels and ICAM-1 staining (**Supp Fig. 1 B,C**), and both produced a greater TEER decrease in the OrganoPlate® than in Transwell® cocultures (**Supp Fig. 1D**).

The proinflammatory cytokines IFN-γ, IL-1β, IL-6 and TNF-α were measured in the culture medium (**Fig. 1F**). In HUVEC monoculture, R848 did not induce any of the four cytokines, consistent with the absence of a TEER response. In the coculture, R848 increased all four cytokines, most strongly at 10 µM: IFN-γ by approximately 16-fold, IL-1β by approximately 2,300-fold, IL-6 by approximately 185-fold and TNF-α by approximately 55-fold relative to vehicle. Given the lack of induction in monoculture, these cytokines most likely originated from the PBMCs.

Immunofluorescence staining of the chips (**Fig. 2A**) showed no apparent changes in cell morphology, adherens junction organization (assessed by VE-Cad staining) or intercellular adhesion molecule-1 (ICAM-1) fluorescence intensity in the HUVEC monoculture. In the coculture, however, ICAM-1 fluorescence intensity increased 1.4 ± 0.06-fold and 1.6 ± 0.04-fold relative to vehicle control at 1 and 10 µM R848, respectively (mean ± s.e.m.; **Fig. 2B**). Endothelial cells typically display a cobblestone morphology, which shifts toward an elongated shape under inflammatory conditions^46^. Accordingly, in the coculture, 10 µM R848 increased endothelial cell elongation from 1.9 ± 0.05 in vehicle control to 2.8 ± 0.05, whereas no such change was seen in the monoculture (**Fig. 2C**).

**Figure 2:**
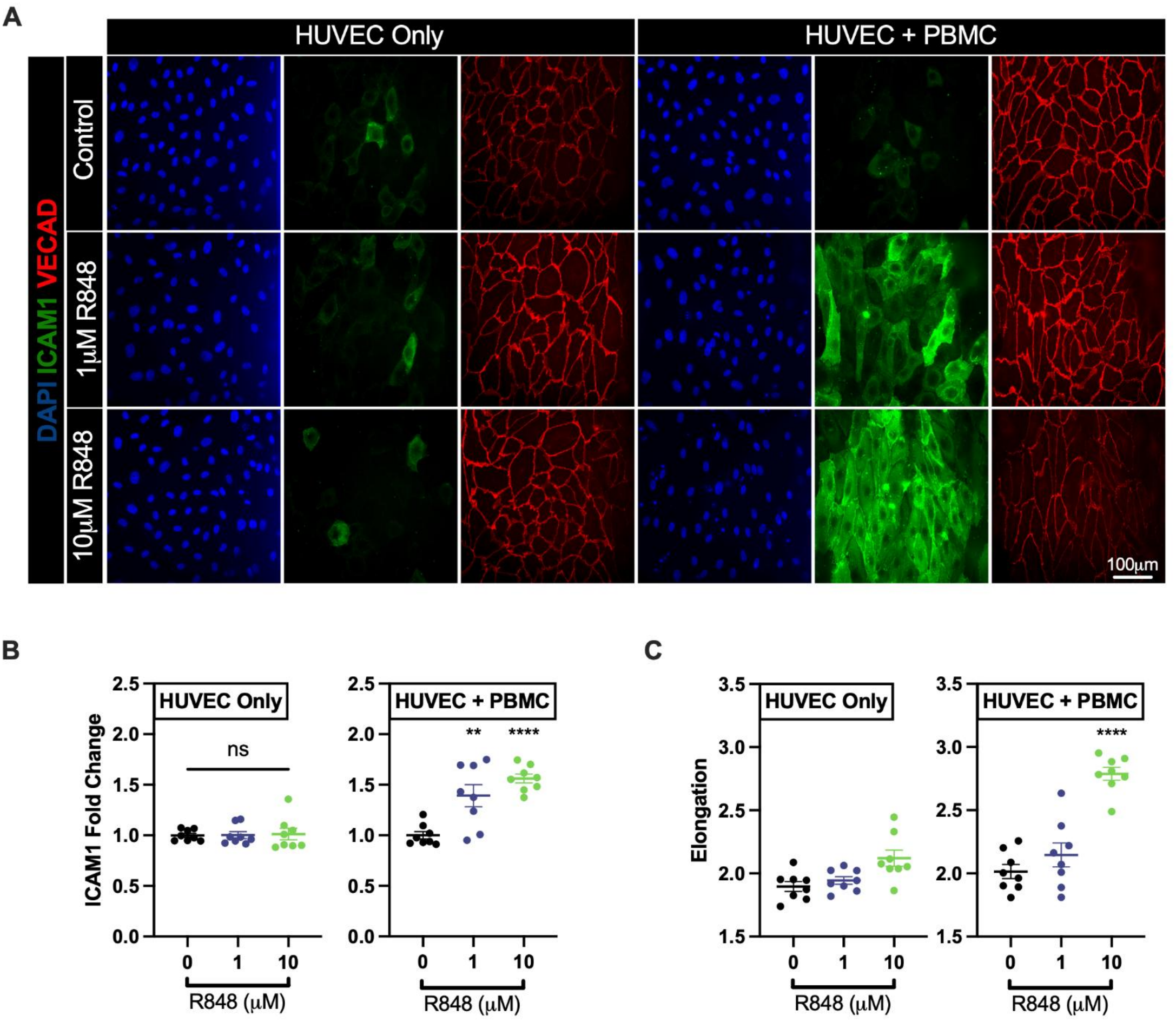
The immunomodulator R848 induces PBMC-dependent endothelial injury in a perfused vascular platform. **A**, Representative images of HUVEC tubules cultured with or without PBMCs and treated for 24 h with vehicle, 1 µM or 10 µM R848 (ICAM-1, green; VE-Cad, red; nuclei, blue; scale bar, 100 µm). **B**, ICAM-1 mean fluorescence intensity (MFI) per chip, shown as fold change relative to the vehicle control of the same culture condition. **C**, Endothelial cell elongation, calculated as the ratio of the major to the minor axis of individual VE-Cad-segmented cells (1 = circular; higher values = more elongated) and averaged per chip. Each point represents one chip (n = 7 chips per condition) from 2 independent experiments with PBMCs from four donors. Bars show mean ± SEM. Statistical significance was assessed by one-way ANOVA with Tukey’s multiple comparisons test. \*\**p* < 0.01, \*\*\*\**p* < 0.0001.

### Daclizumab induces concentration- and PBMC-dependent endothelial barrier disruption

A panel of commercially available small molecules and biologics associated with vasculitis in clinical reports^1,2,47^ was tested in monoculture and coculture (**Supp Fig. 2**). In this initial single-donor panel, gemcitabine and dasatinib reduced TEER with and without PBMCs, consistent with direct endothelial effects, whereas clozapine and docetaxel mainly reduced TEER in the presence of PBMCs (**Supp Figs 2 & 3**). The monoclonal antibody daclizumab, targeting interleukin-2 receptor alpha (IL-2Rα) and previously marketed as Zinbryta® until its withdrawal in 2018^48^, produced the largest PBMC-dependent TEER decrease in the panel. Daclizumab did not change TEER in monoculture across the concentrations tested (**Fig. 3A**), whereas it reduced TEER in the coculture in a concentration-dependent manner. No significant decrease was observed at 0.1 and 0.3 µg/mL. At concentrations of 1.0, 3.0, 10.0, 30.0 and 100.0 µg/mL, normalized TEER decreased from 0.87 ± 0.03 to 0.75 ± 0.06, 0.65 ± 0.05, 0.54 ± 0.04, 0.53 ± 0.03 and 0.52 ± 0.03, respectively, by 24 h (**Fig. 3B**). Concentrations up to 30 µg/mL are within the range of reported clinical serum levels^49^, so the response began at about 30-fold below the reported peak concentration.

**Figure 3.**
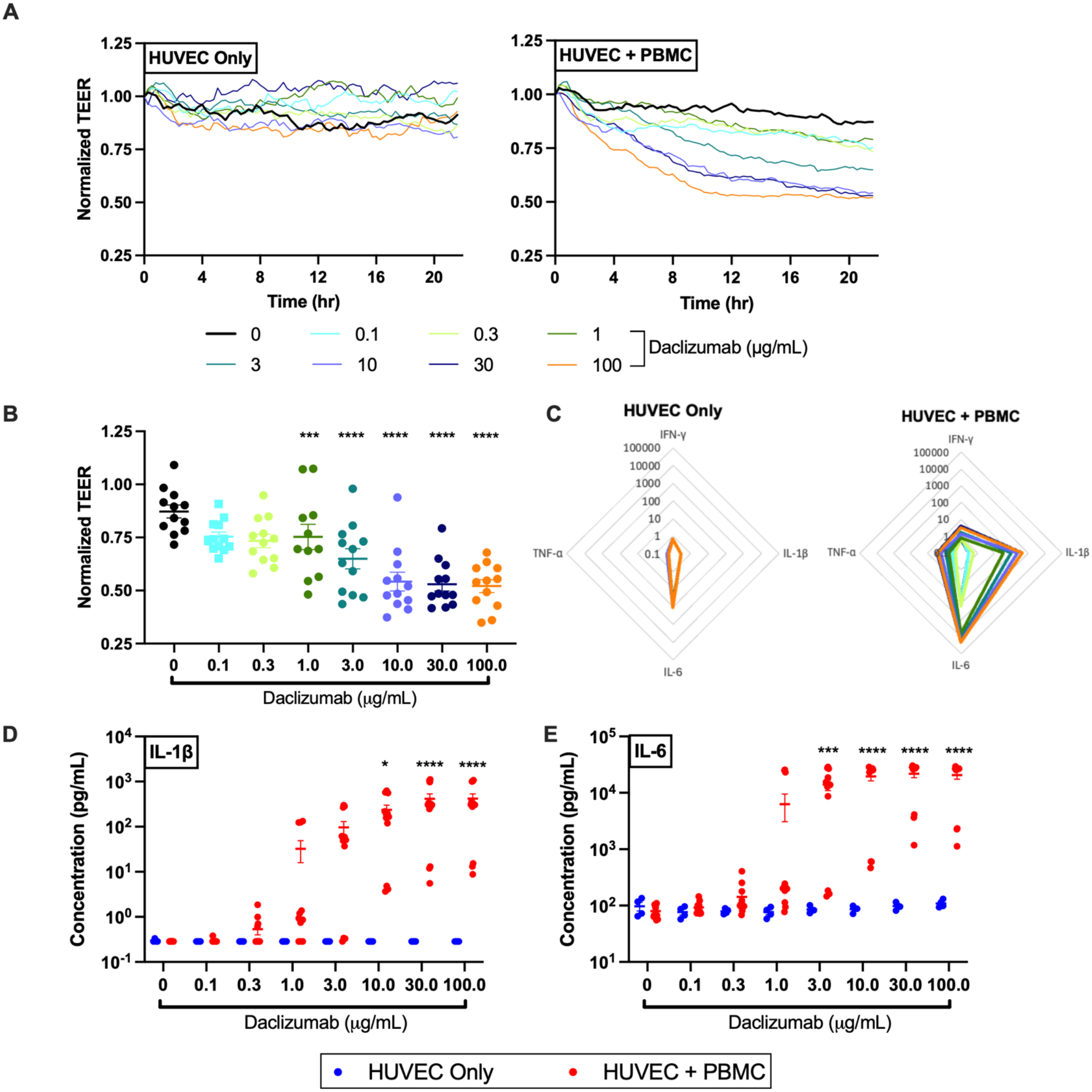
Daclizumab elicits a concentration-dependent, immune-mediated vascular injury response. **A,** Normalized TEER over time of HUVEC-only (left) and HUVEC + PBMC (right) chips treated with vehicle (0) or daclizumab at the concentrations indicated by the color key. Lines show the mean of n = 4 (HUVEC-only) or n = 12 (HUVEC + PBMC) chips. **B,** Normalized TEER of HUVEC + PBMC chips at the final time point in **(A)** across daclizumab concentrations (colors as in **A**). Each point is one chip (n = 12 per concentration); horizontal lines and error bars show mean ± s.e.m. **C,** Radar plots of IFN-γ, IL-1β, IL-6 and TNF-α concentrations (pg/mL, log scale) in culture medium after 24 h of treatment of HUVEC-only (left) and HUVEC + PBMC (right) chips, measured by MSD. Each polygon shows the mean of 4-12 chips at one daclizumab concentration (colors as in A). **D,E,** IL-1β (**D**) and IL-6 (**E**) in culture medium. Each point is one chip, and lines show mean ± s.e.m. (HUVEC-only, n = 3-4 chips per concentration; HUVEC + PBMC, n = 12 chips, three per donor). Blue, HUVEC-only; red, HUVEC + PBMC. Data are from two independent experiments with PBMCs from four donors (two donors per experiment). In **B**, significance was assessed by one-way ANOVA with Dunnett’s multiple comparisons test against vehicle, \*\*\**p* < 0.001, \*\*\*\**p* < 0.0001. In **D,E,** Statistical significance was determined by one-way ANOVA with Šídák’s multiple comparisons test for cytokines against the vehicle control within their respective group (HUVEC Only or HUVEC+PBMC); \**p* < 0.05, ***p < 0.001, \*\*\*\**p* < 0.0001

The proinflammatory cytokine profile showed analogous responses, with no significant changes in the monoculture and a concentration-dependent response in the presence of PBMCs (**Fig. 3C**). No significant changes were detected at 0.1 and 0.3 µg/mL, whereas significant elevations were detected from 1.0 µg/mL, most notably for IL-1β and IL-6. At the highest concentration of 100 µg/mL daclizumab, IL-1β levels rose from 0.28 ± 0.0002 in untreated control cultures to 418.6 ± 113.8 pg/mL, and IL-6 rose from 79.33 ± 5.95 to 20,720 ± 3288 pg/mL.

VE-Cad and ICAM-1 immunofluorescence showed consistent findings, with changes at increasing daclizumab concentrations (**Fig. 4A**). Quantification showed no significant changes in ICAM-1 fluorescence intensity in the absence of PBMCs. In the coculture, significant increases were first detected at 1.0 µg/mL daclizumab and became more pronounced at higher concentrations, reaching a 2.60 ± 0.1-fold increase over control at the 100 µg/mL (**Fig. 4B**). Significant changes in endothelial elongation were first observed at 3.0 µg/mL, with the largest change recorded at 30.0 µg/mL, from 1.85 ± 0.02 in the control to 2.32 ± 0.06 (**Fig. 4C**).

**Figure 4:**
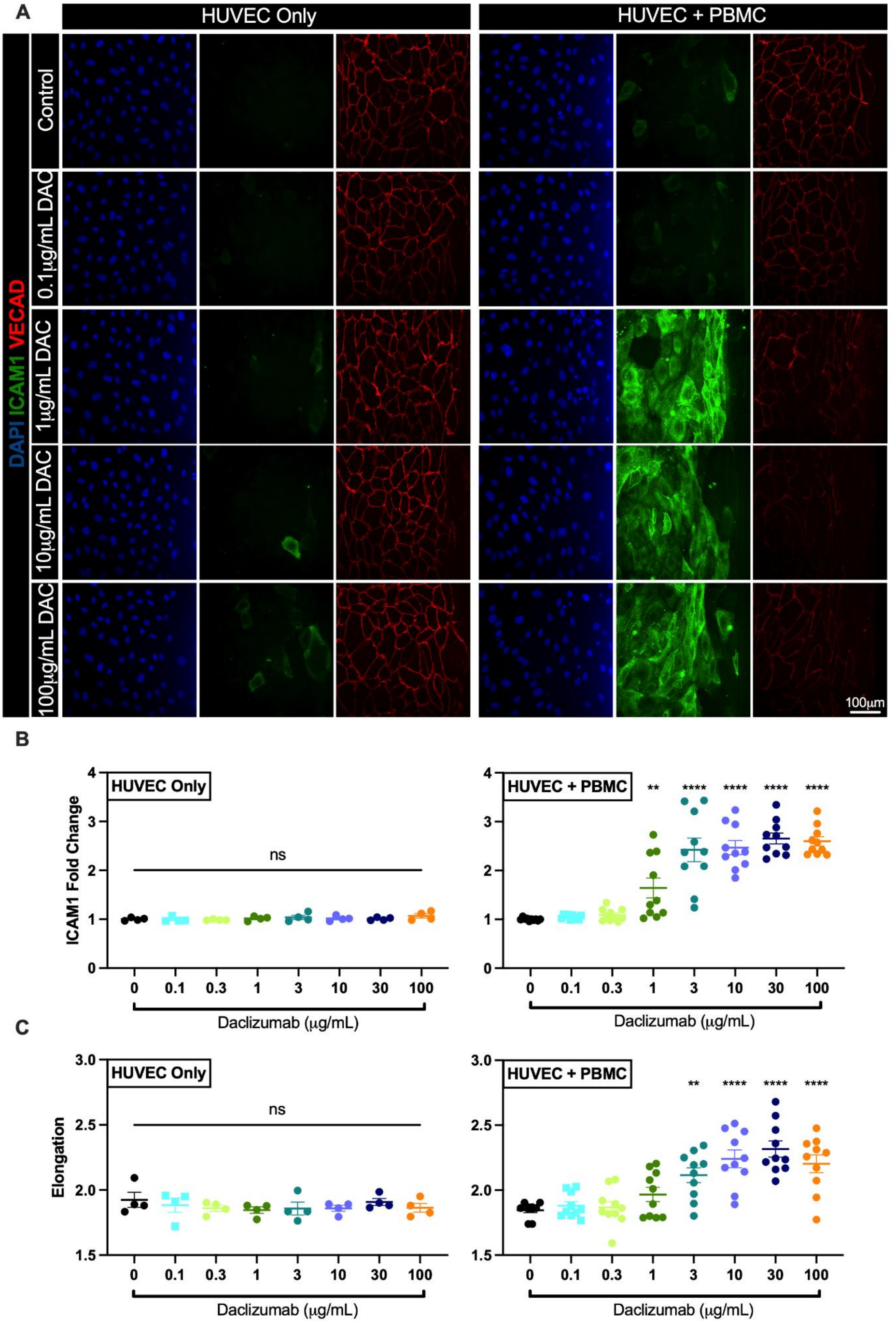
Quantitative imaging resolves the immune-dependent endothelial response to daclizumab. **A**, Representative images of HUVEC-only (left) and HUVEC + PBMC (right) tubules after 24 h of treatment with vehicle (control) or daclizumab (DAC) at 0.1, 1, 10 or 100 µg/mL (DAPI, blue; ICAM-1, green; VE-cad, red; scale bar, 100 µm). Images are shown for a subset of the concentrations tested. **B**, ICAM-1 mean fluorescence intensity per chip, shown as fold change relative to the vehicle control of the same culture condition. **C**, Endothelial cell elongation (ratio of the major to the minor axis of VE-Cad-segmented cells; 1 = circular), averaged per chip. Panels **A-C** are from the same experiments as Fig. 3: TEER and culture medium were collected before the chips were fixed and stained, and **B** and **C** include all concentrations tested (0.1-100 µg/mL; colors as in Fig. 3). Each point represents one chip (n = 4 HUVEC-only chips and n = 10 HUVEC + PBMC chips per concentration); horizontal lines and error bars show mean ± SEM. Three technical replicates for each of four PBMC donors; two donors per independent experiment. Statistical significance was assessed separately for each culture condition by [ordinary one-way ANOVA with Dunnett’s multiple comparisons test against the vehicle control]. ns, not significant; \*\**p* < 0.01, \*\*\*\**p* < 0.0001.

Together, the TEER, cytokine and imaging data indicate a consistent, concentration- and PBMC-dependent iDIVI response to daclizumab.

### Pharmacological TAK1 inhibition enables mechanistic interrogation of daclizumab-induced iDIVI

Having shown that daclizumab induces PBMC-dependent endothelial injury in this system, the model was used to test whether iDIVI can be mechanistically interrogated by suppressing inflammatory signaling. For this purpose, transforming growth factor-β-activated kinase 1 (TAK1) was selected as an example of a nodal kinase. TAK1 is a central inflammatory mediator that relays signals downstream of multiple proinflammatory pathways^50,51^, and is expressed in both endothelial cells and PBMCs, where it regulates inflammation and barrier function^38,51^ (**Fig. 5A**). Pharmacological inhibition of TAK1 therefore provided a means to broadly suppress inflammatory signaling in the coculture and to test the effect on daclizumab-induced injury. Cocultures of PBMCs and endothelial cells were pretreated with the TAK1 inhibitor 5Z-7-oxozeaenol (100 nM, 45 min) prior to adding daclizumab. 5Z-7-oxozeaenol is an established TAK1 inhibitor^50^ but its effects on the barrier were concentration-dependent. At 300 nM and above, 5Z-7-oxozeaenol reduced TEER in endothelial-only chips, and its protection in coculture diminished at 300 nM and was lost at 1 µM (**Supp Fig. 4B**). At 100 nM, it attenuated the daclizumab-induced TEER decrease without altering the endothelial-only barrier and suppressed cytokine release from LPS-stimulated PBMCs (**Supp Fig. 4A, B**). This concentration was therefore used in subsequent experiments.

**Figure 5:**
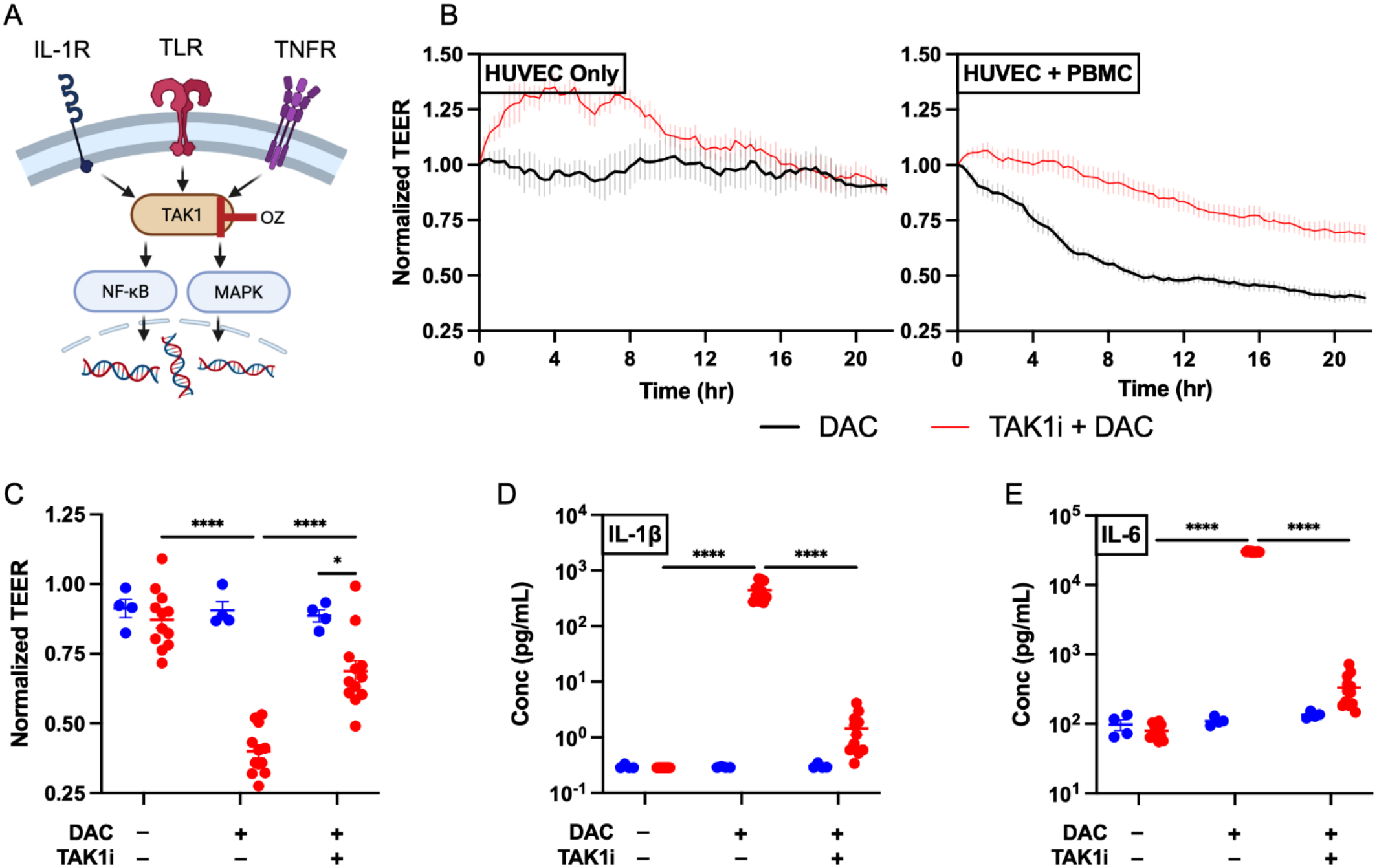
Pharmacological TAK1 inhibition probes the inflammatory signaling underlying daclizumab-induced vascular injury. **A**, Schematic of TAK1 as a nodal kinase downstream of IL-1R, TLR and TNFR signaling, activating NF-κB and MAPK pathways. **B-E**, HUVEC-only and HUVEC + PBMC chips were treated with vehicle, 10 µg/mL daclizumab (DAC) or 10 µg/mL DAC with the TAK1 inhibitor 5Z-7-oxozeaenol (TAK1i; 100 nM, added 45 min before DAC). Readouts were collected over 24 h. **B**, TEER over time, normalized to each chip’s initial reading. Black, DAC; red, TAK1i + DAC. Lines show mean ± s.e.m. **C**, TEER comparison at 24 hours. Blue, HUVEC only; red, HUVEC + PBMC.**D**, IL-1β in supernatants. **E**, IL-6 in supernatants. In **C-E**, each point is one chip and lines show mean ± s.e.m. n = 12 chips per group (three technical replicates for each of four PBMC donors; two donors per independent experiment). Statistical significance was determined by two-way ANOVA with Tukey’s multiple comparisons test for TEER (**C**) and Šídák’s multiple comparisons test for cytokines (**D**,**E**); \**p* < 0.05, \*\*\*\**p*< 0.0001.

In the HUVEC monoculture system, pretreatment with the TAK1 inhibitor produced an initial increase in TEER but no net change was observed at the end of the time course (**Fig 5B**): at 24 hours, the monoculture showed normalized TEER values of 0.91 ± 0.03, 0.91 ± 0.03, and 0.88 ± 0.02 for the control, daclizumab-treated, and TAK1-inhibited daclizumab-treated conditions, respectively. In the HUVEC + PBMCs coculture, the TEER decrease induced by 10.0 µg/mL daclizumab was attenuated when TAK1 was inhibited. Normalized TEER fell from 0.87 ± 0.03 to 0.40 ± 0.02 with daclizumab treatment, and a significant recovery to 0.69 ± 0.04 was observed with TAK1 inhibition (**Fig. 5C**).

Suppression of inflammatory signaling was reflected in reduced proinflammatory cytokines. In the daclizumab-treated coculture, TAK1 inhibition decreased mean IL-1β levels approximately 307-fold (from [442.5 ± 48.3] to [1.44 ± 0.34] pg/mL; **Fig. 5D**) and IL-6 levels approximately 91-fold (from [30,299 ± 164.4] to [331.8 ± 50.9] pg/mL; **Fig. 5E**).

TAK1 inhibition also attenuated the endothelial and immune-cell readouts of iDIVI. Daclizumab-induced ICAM-1 fluorescence intensity decreased with TAK1 inhibition: the daclizumab group showed a 2.9 ± 0.1-fold increase over control, versus a non-significant 1.2 ± 0.07-fold change in the TAK1-inhibited group (**Fig. 6 A, B**). Control and TAK1-inhibited groups showed similar endothelial elongation (1.85 ± 0.02 and 1.82 ± 0.03, respectively), whereas the daclizumab-only group was significantly elevated (2.32 ± 0.06; **Fig. 6C**). Relative to daclizumab alone, TAK1 inhibition also significantly reduced the number of adhered CD45⁺ PBMCs (**Fig. 6 D, E**).

**Figure 6:**
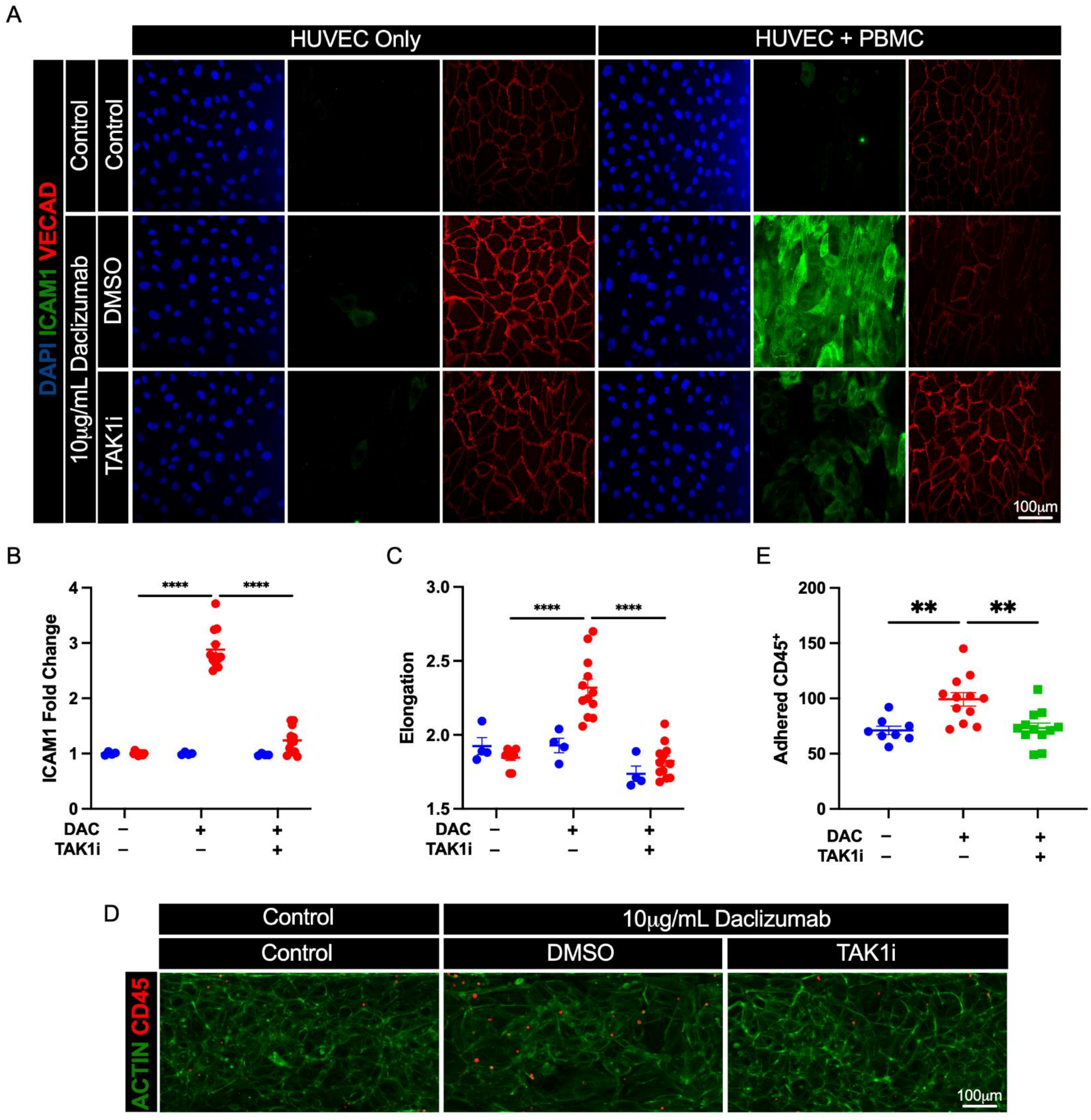
Inhibition of inflammatory signaling attenuates immune adhesion and endothelial activation in daclizumab-induced vascular injury. **A-E**, HUVEC-only and HUVEC + PBMC chips were pretreated with the TAK1 inhibitor (TAK1i; 100 nM) or vehicle (DMSO) for 45 min, then exposed to 10 µg/mL daclizumab (DAC) or control for 24 h before fixation and imaging. ICAM-1 and CD45 were stained on separate chips. **A**, Representative images of nuclei (DAPI, blue), ICAM-1 (green) and VE-cad (red). Scale bar, 100 µm. **B**, ICAM-1 fluorescence intensity, shown as fold change relative to the vehicle control of the same cell condition. **C**, Endothelial elongation, quantified from VE-Cad images. **D**, Representative images of F-actin (green) and adhered CD45⁺ cells (red) in HUVEC + PBMC chips. Scale bar, 100 µm. **E**, Number of adhered CD45⁺ cells per region of interest. In **B** and **C**, blue symbols denote HUVEC only and red symbols denote HUVEC + PBMC. Chips represent four PBMC donors, run in duplicate (control, **E**) or triplicate (DAC and TAK1i groups). Statistical significance was determined by two-way ANOVA with Šídák’s multiple comparisons test for ICAM-1 intensity and elongation (**B**,**C**) and by ordinary one-way ANOVA with Tukey’s multiple comparisons test for adhesion (**E**); \*\**p* < 0.01, \*\*\*\**p* < 0.0001.

Together, broad suppression of inflammatory signaling through TAK1 inhibition attenuated barrier disruption, cytokine release, endothelial activation and PBMC adhesion in daclizumab-induced iDIVI response.

## Discussion

Immune-mediated drug-induced vascular injury (iDIVI) can be a serious safety liability^1–3^ for which predictive preclinical tools are lacking^7,8^. Endothelial monocultures cannot capture injury that arises from immune activation. Existing endothelial-immune coculture models have mostly relied on LPS, cytokines or mitogen-activated PBMCs^31,32^. The immune-competent vascular coculture described here addresses this gap by combining a membrane-free endothelial tubule under bidirectional, gravity-driven flow with primary PBMCs in a 64-chip, glass-bottom plate. The format supports real-time TEER measurements across the whole plate, phase-contrast imaging during culture, endpoint high-content imaging and cytokine measurements from the same chips. Across a TLR7/8 agonist, a biologic with reported vasculitis and an inhibitor of a nodal inflammatory-signaling kinase, the platform distinguished immune-dependent from direct endothelial effects, associated injury with cytokine release and showed that inhibiting inflammatory signaling attenuated immune-mediated injury in this system. These features position the model for hazard identification and mechanistic follow-up of iDIVI, as a complement to, rather than a replacement for, *in vivo* and clinical assessment.

The central finding, that the endothelial response depended on the immune compartment, supports including immune cells in vascular safety models because DIVI can arise directly at the endothelium^52,53^ or secondarily to immune activation^3,4,43^. R848 illustrates this distinction. In this system, HUVECs did not respond directly to R848, a TLR7/8 agonist, although endothelial TLR expression varies with source and conditions^54,55^. Consistent with this, R848 caused no barrier loss or morphological change in HUVEC monocultures, whereas coculture with PBMCs, which respond to R848, produced barrier loss, morphological change, increased ICAM-1 fluorescence intensity and release of TNF-α, IFN-γ, IL-1β and IL-6, all of which can activate endothelium and promote vascular injury^31,43–45^. These cytokines are produced mainly by monocytes (IL-1β, TNF-α) and by T and NK cells (IFN-γ, TNF-α), and IL-6 by multiple cell types, including endothelial cells^44,56–58^. The lack of R848-induced TNF-α, IFN-γ and IL-1β in HUVEC monocultures points to PBMC-derived mediators as likely contributors to injury. HUVECs secreted IL-6 at baseline, which R848 did not change, and direct cytokine stimulation raised endothelial IL-6 well below the levels seen in R848-treated cocultures, so PBMCs were probably the main source, although a secondary endothelial contribution cannot be excluded^44,54,55^. The cellular sources were not measured. Cytokine-driven induction of endothelial TLR7/8^55^, which would permit secondary responsiveness to R848, may also contribute but was not tested. By detecting injury that monocultures did not, the model addresses a limitation of endothelial-only assays.

The compound panel extended this principle to drugs implicated in vascular injury through case reports and post-marketing data, including small molecules and biologics. Five of 12 compounds reduced TEER: gemcitabine and dasatinib with or without PBMCs, and clozapine, docetaxel and daclizumab mainly in the presence of PBMCs (**Supp Figs 2 and 3**). Daclizumab, an antibody against IL-2Rα, produced the largest PBMC-dependent TEER decrease in this setup and was therefore characterized further. It was voluntarily withdrawn in 2018 after reports of inflammatory brain disorders^48,59^ and had previously been associated with central nervous system vasculitis^60,61^ and hepatotoxicity^48,62,63^. In the coculture, daclizumab induced concentration-dependent vascular injury, with effects detectable from 1 µg/mL, approximately 30-fold below the reported steady-state peak serum concentration of about 30 µg/mL^49^, whereas endothelial cells alone were unaffected. A plausible mechanism, which was not tested, begins with blockade of IL-2Rα, which limits T-cell activation but increases IL-2 availability to CD56^bright^ NK cells and promotes their proliferation and activation^64,65^. Although exogenous IL-2 was not added, prior work suggests endothelial cells can modulate IL-2 availability in PBMC cultures, thereby enhancing CD56^bright^ NK-cell expansion in the presence of daclizumab^32,66^. Consistent with this, TNF-α and IFN-γ increased in a concentration-dependent manner, which could originate from CD56^bright^ NK cells or activated T cells and could in turn activate monocytes^56,57^. The increases in IL-1β, which is mainly monocyte-derived^67^, and in IL-6 may reflect this downstream monocyte activation. This sequence is offered as a testable hypothesis that illustrates the mechanistic questions the model can generate. Defining the mechanism of daclizumab toxicity was beyond the scope of this study, and the immune-cell subsets and cytokine sources were not profiled. Cytokine release coincided with endothelial activation and TEER loss only in coculture, which is consistent with the capacity of these cytokines to activate endothelium and disrupt barrier function^31,43–45^, although a causal role for them was not demonstrated.

The model also supports mechanistic interrogation of iDIVI. TAK1 is a nodal kinase that integrates multiple proinflammatory signaling pathways downstream of TLRs, IL-1R and TNFR and activates NF-κB and MAPK^50,51^. It was inhibited as a probe of convergent inflammatory signaling because the injury coincided with elevated cytokines and endothelial activation. TAK1 also supports endothelial junctional integrity^38^, so the inhibitor concentration was selected by titration. At 100 nM, close to the reported cellular potency of 5Z-7-oxozeaenol for TAK1^68^, the barrier of endothelial-only chips was preserved. At this concentration, TAK1 inhibition reduced proinflammatory cytokine release. It also attenuated daclizumab-induced TEER loss, endothelial activation, morphological change and PBMC adhesion. These data are consistent with a contribution of TAK1-dependent signaling to daclizumab-induced injury and indicate that suppressing inflammatory signaling can attenuate iDIVI in this system. The cell type responsible was not resolved because the inhibitor acts on both endothelial cells and PBMCs; cell-specific approaches would be needed to address this. The same approach could be used to test candidate mitigation strategies for iDIVI.

This study has limitations. The compound panel used a single donor and a 24 h exposure, so compounds that produced limited responses may reflect assay sensitivity and not absence of hazard. Four PBMC donors capture only part of inter-individual variability, and the sensitivity and specificity of the platform across a larger, clinically annotated set of compounds remain to be established. The coculture medium is a compromise, as endothelial media that preserve the barrier reduced PBMC cytokine responses relative to RPMI, which did not sustain barrier integrity (data not shown). Barrier integrity was assessed mainly by TEER, and an orthogonal permeability measurement would strengthen the data. The endothelium consisted of venous HUVECs under gravity-driven, bidirectional flow with intermittent shear stress of 0-1.4 dyne/cm² (manufacturer’s specification), which is at or below physiological venous levels^69^ and only partly represents the vascular beds affected by DIVI. These findings therefore represent an initial proof of concept.

Several extensions could broaden the platform. Longer exposures (up to 72 h) with repeated dosing and longitudinal sampling could capture delayed or chronic injury, and defined immune subsets such as dendritic cells or T cells could reveal further immune-mediated barrier disruption^31,39^. Serum- or plasma-supplemented medium could improve the solubility of poorly soluble compounds and capture protein binding. Autologous plasma from patients or from donors exposed to a drug would allow anti-drug antibody effects^4^ and population variability to be examined, while arterial or organ-specific endothelium^40^ and higher, sustained or unidirectional shear^69^ would improve physiological relevance.

By combining human endothelium, primary immune cells and perfusion in a 64-chip plate, this model detected immune-dependent vascular injury that endothelial-only chips missed. Animal studies are limited by species differences in immune responses^14,15^, and static or endothelial-only systems lack the immune component. Pump-driven or membrane-based chips^21,22^ add physiological complexity but are harder to scale, whereas the glass-bottom plate used here supports real-time TEER measurement across all chips, which suits screening. The same platform allowed inflammatory signaling to be interrogated pharmacologically, linking hazard identification to mechanism. Together, these features establish this 3D, perfused, immune-competent vascular coculture as a human-relevant microphysiological system that could flag immune-mediated vascular liabilities early in drug development, focus animal studies on the compounds that need them and help reduce animal use^18,19^.

## Acknowledgements

The authors thank Dinesh Bangari, Peter Piepenhagen, Birgit Fogal and Ambroise Garry for helpful discussions, and Lucy-Ellen Brady for laboratory operations support. EW was supported as an intern at Sanofi by the National Science Foundation and the industrial members of the Center for Advanced Design and Manufacturing of Integrated Microfluidics (NSF I-UCRC award IIP-1841509) and thanks Quinton Smith for academic advising. Illustrations were created in BioRender.

## Author Contributions

EW performed and analyzed experiments. DS and PB conceived and supervised the project. DS designed and analyzed experiments. EW and DS wrote the manuscript. CK, KA and PB provided intellectual feedback. All authors reviewed and approved the final manuscript.

## Data availability

The data that support the findings of this study are available from the corresponding author upon reasonable request.

---

**Supplementary Fig. 1.**
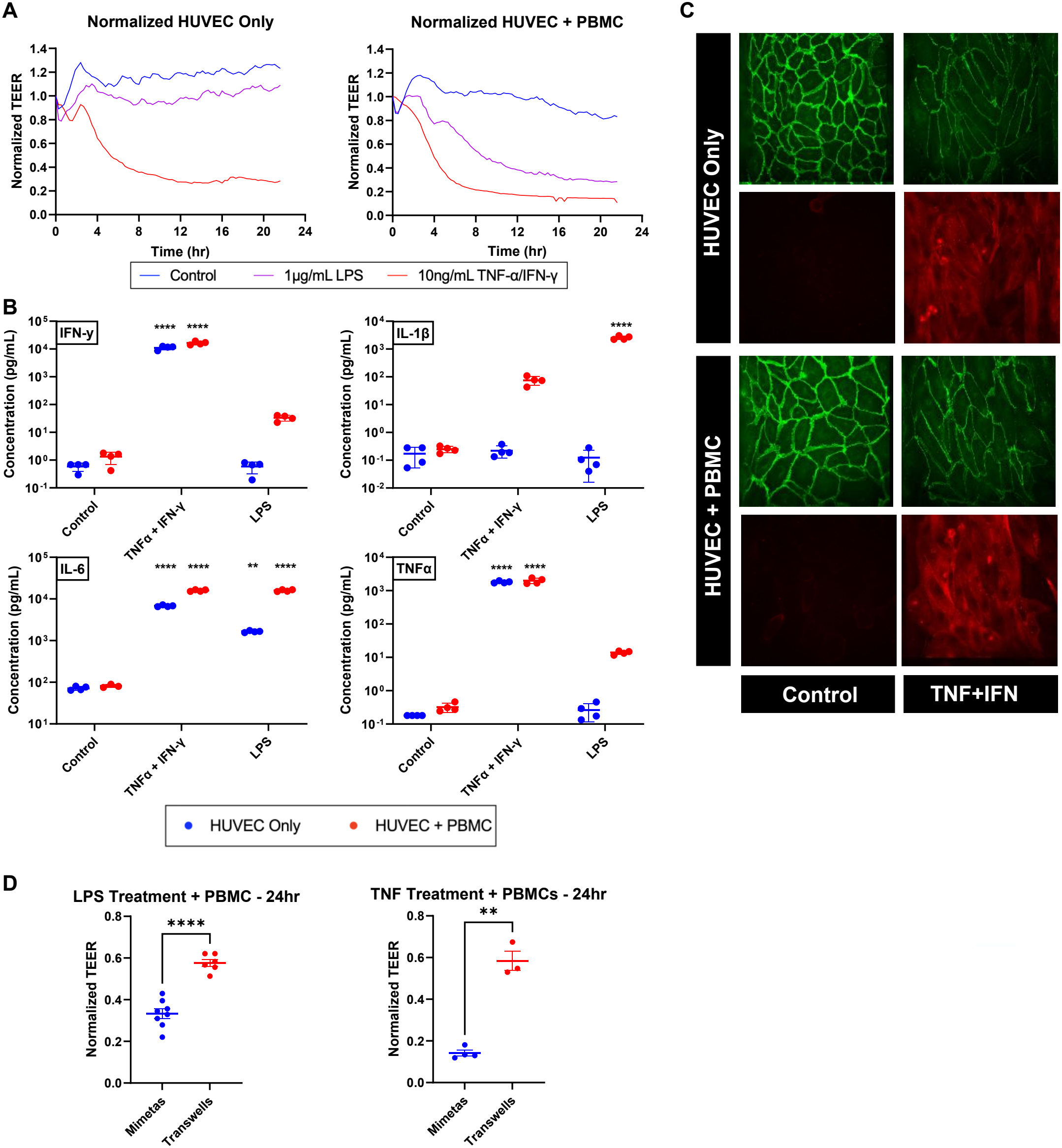
Responses of the chips to direct and PBMC-mediated inflammatory stimuli and comparison with Transwell® cultures. **A,** Normalized TEER of HUVEC-only (left) and HUVEC + PBMC (right) chips treated with vehicle (control), 1 µg/mL LPS or 10 ng/mL each of TNF-α and IFN-γ. TEER was recorded for 24 h and normalized to each chip’s initial reading. Lines show the mean of n = 4 chips per group. **B,** IFN-γ, IL-1β, IL-6 and TNF-α in culture medium at 24 h, measured by MSD immunoassay. Each point is one chip (n = 3– 4 per group), and lines show mean ± s.d. IFN-γ and TNF-α under TNF-α + IFN-γ include the added recombinant proteins. Statistical significance was determined by one-way ANOVA with Dunnett’s multiple comparisons test for cytokines against the vehicle control within their respective group (HUVEC Only or HUVEC+PBMC); \*\**p* < 0.01, \*\*\*\**p* < 0.0001. **C,** Representative images of HUVEC-only and HUVEC + PBMC tubules after 24 h of vehicle (control) or TNF-α + IFN-γ, stained for VE-Cad (green) and ICAM-1 (red). **D,** Normalized TEER 24 h after stimulation with 1 µg/mL LPS (left) or 10 ng/mL TNF-α and IFN-γ (right) in the presence of PBMCs, in OrganoPlate® chips and Transwell® inserts. Each point is one chip or insert (OrganoPlate® and Transwell®, n = 8 and 6 for LPS, n = 4 and 3 for TNF-α + IFN-γ); lines show mean ± s.e.m. \*\**p* < 0.01, \*\*\*\**p* < 0.0001.

**Supplementary Fig. 2.**
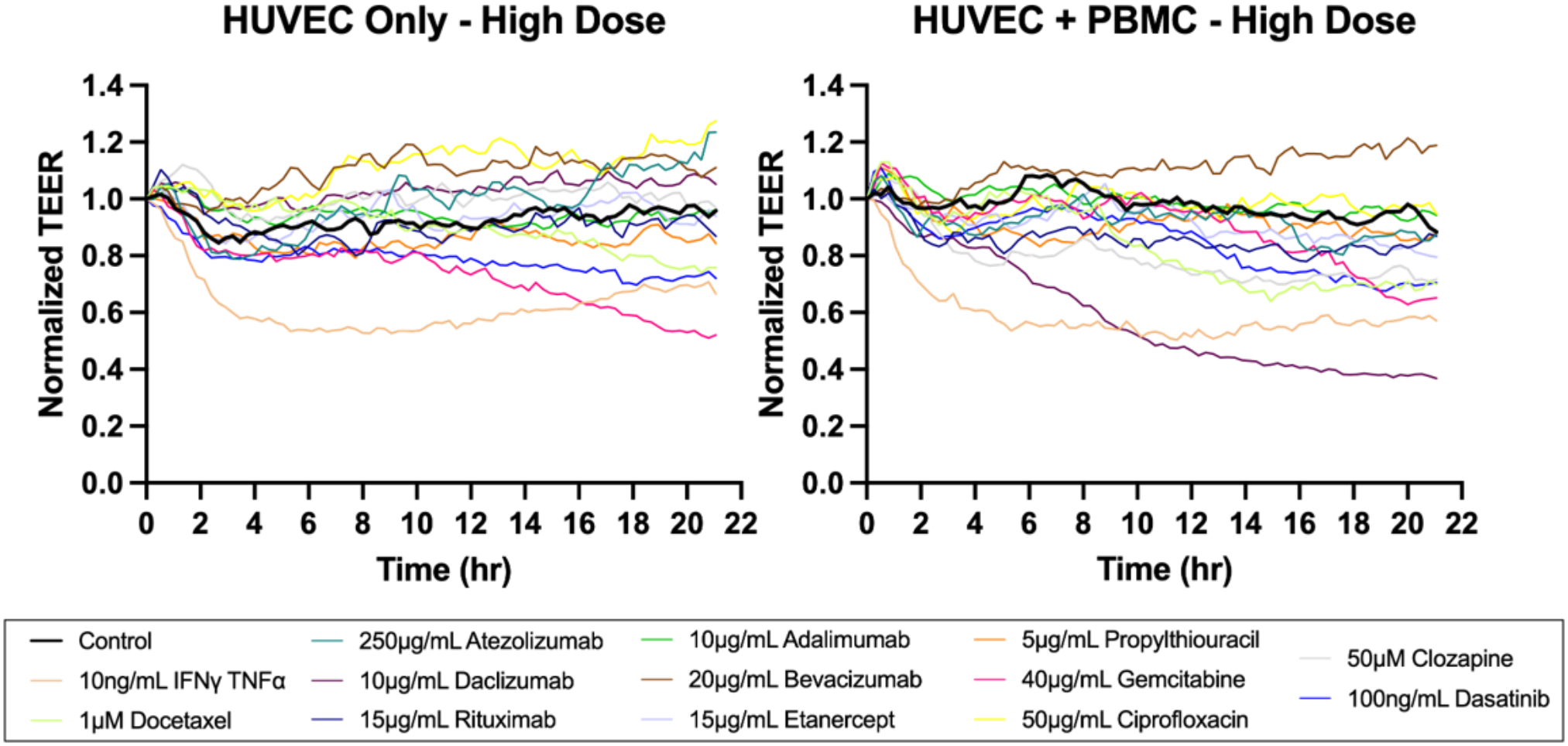
Panel of vasculitis-associated compounds tested in HUVEC-only and HUVEC + PBMC chips. Normalized TEER of HUVEC-only (left) and HUVEC + PBMC (right) chips treated with each of 12 compounds at a single high concentration, recorded for 24 h and normalized to each chip’s initial reading. Compounds were selected from clinical reports of vasculitis or immune-mediated vascular adverse events; their types, indications, market status, reported peak serum concentrations (Cmax) and tested concentrations are listed in Supplementary Table 1. Concentrations were not matched to Cmax. Control chips received vehicle (control); 10 ng/mL each of TNF-α and IFN-γ served as a positive control. Traces show the mean of three technical replicates (chips) per compound. PBMCs from a single donor with a strong response to multiple TLR agonists were used to establish the panel-based assay and to identify candidate compounds causing iDIVI. No statistical testing was performed.

**Supplementary Fig. 3.**
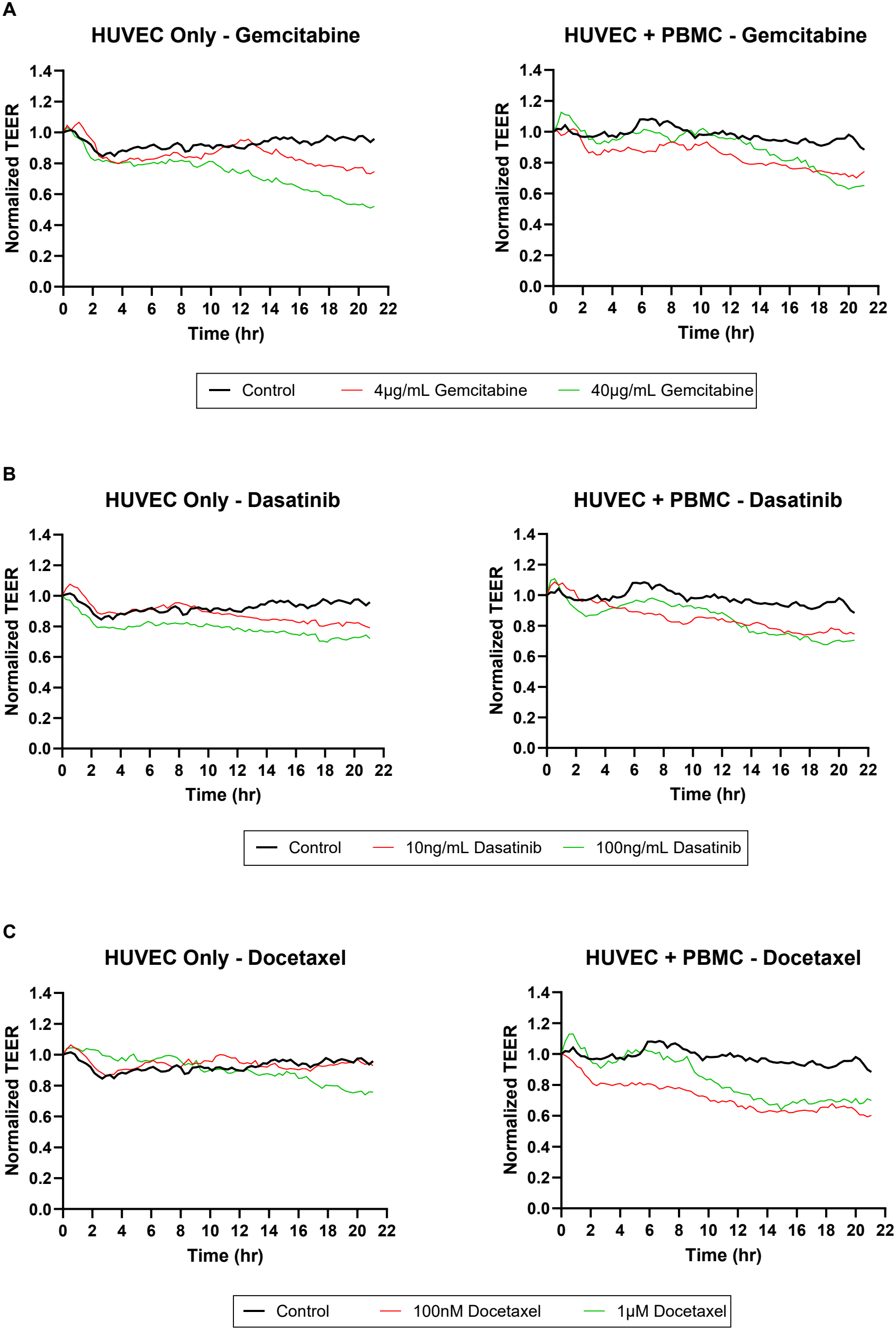
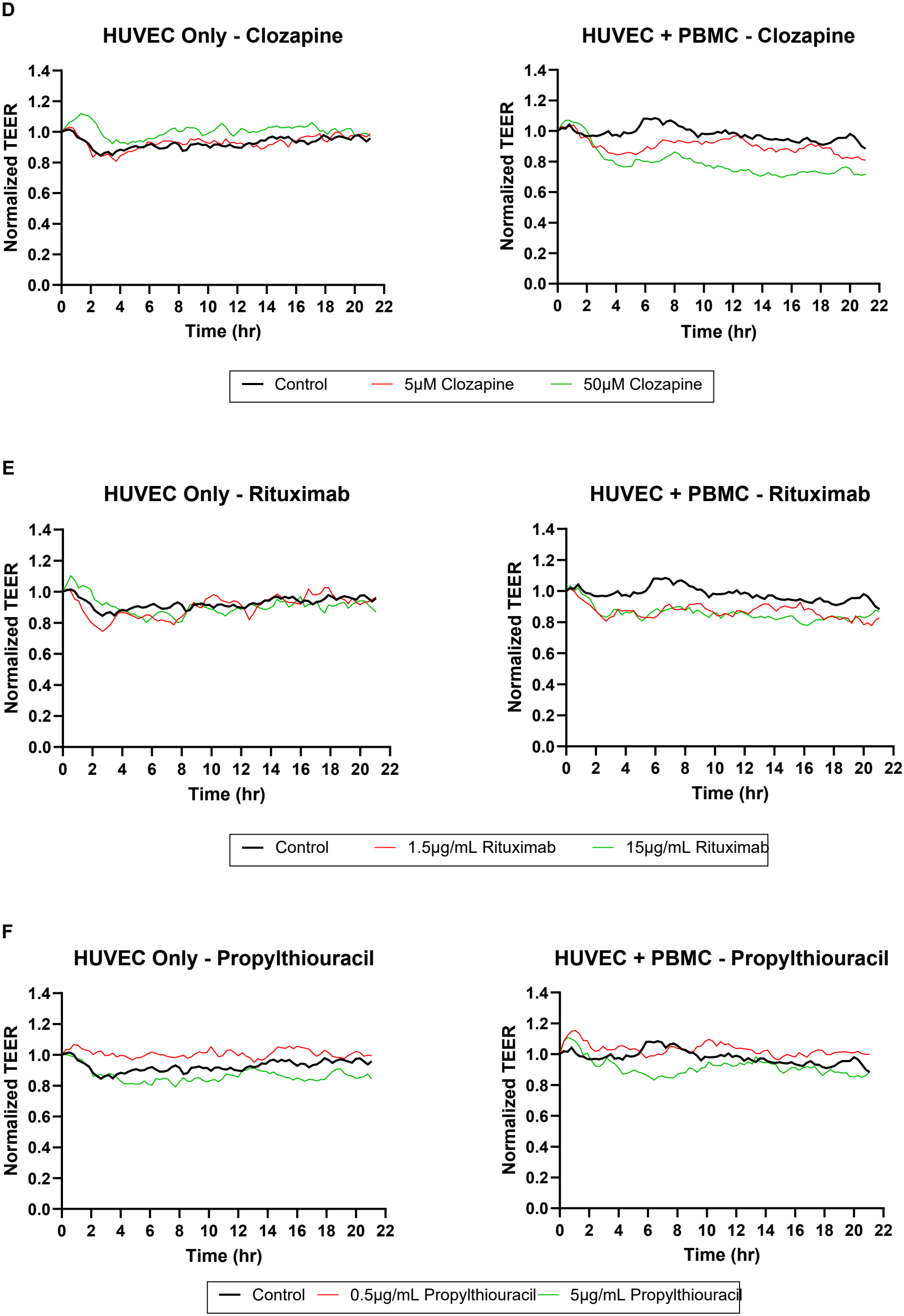
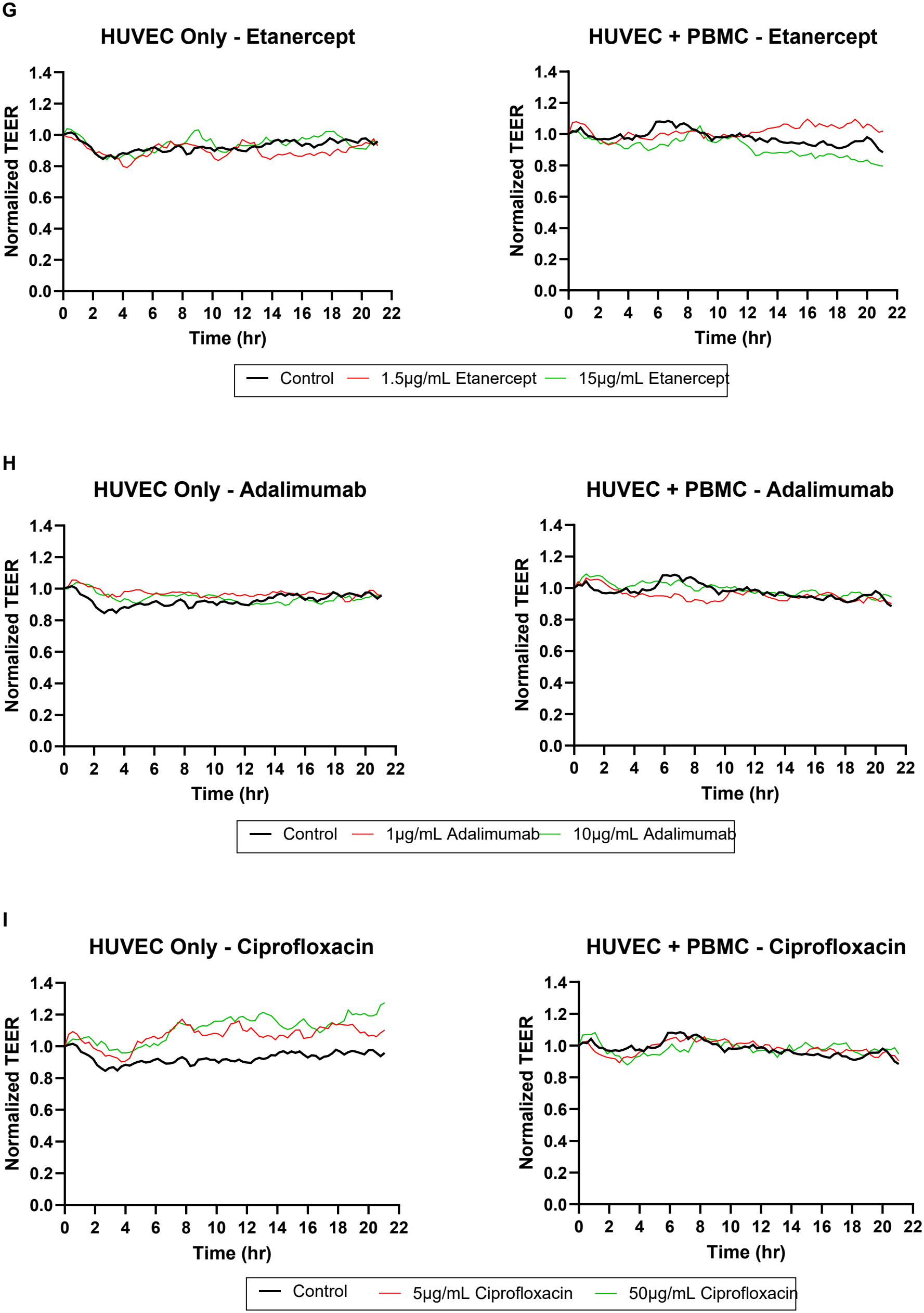
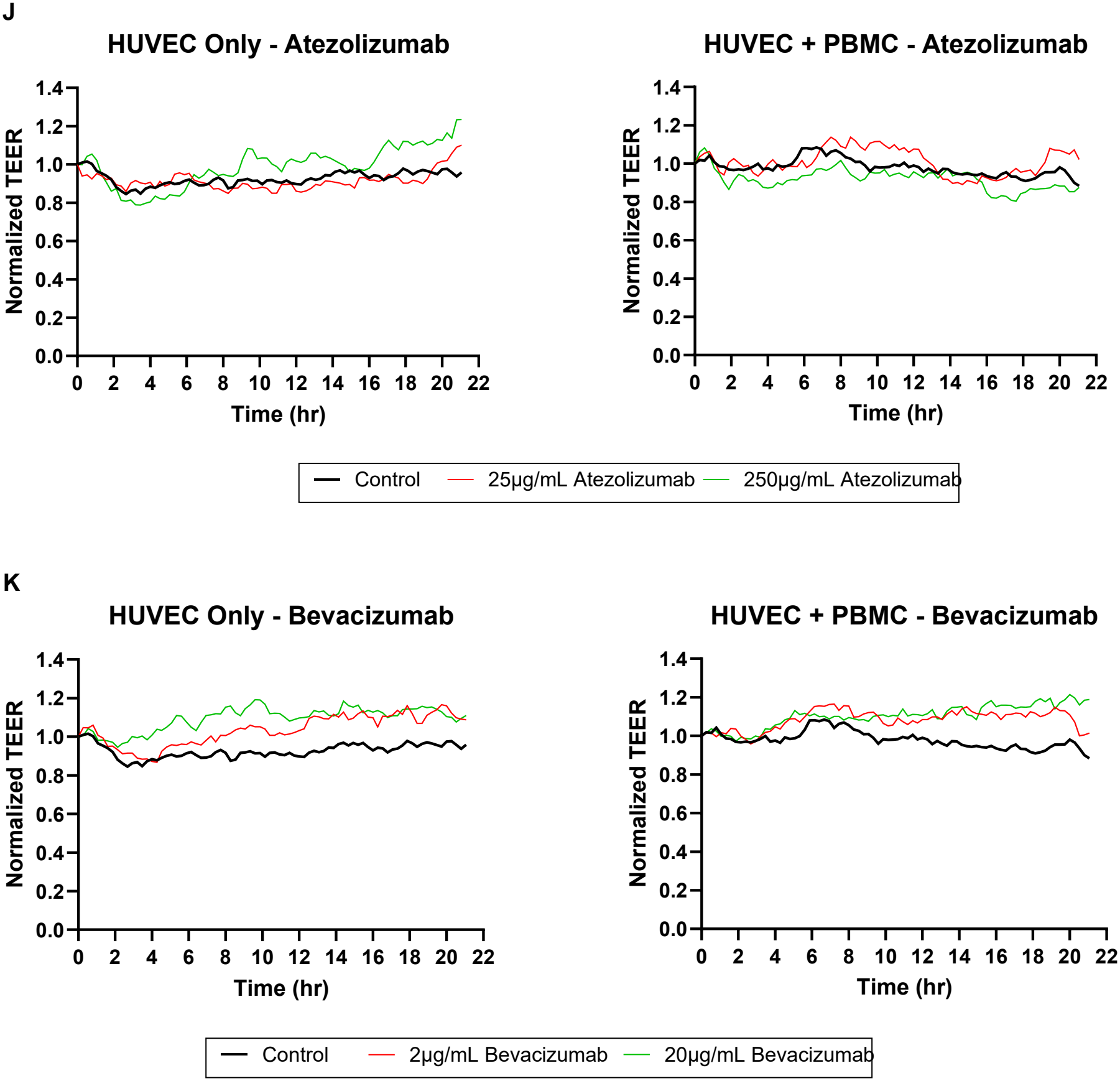
Effect of the compound panel on TEER in HUVEC-only and HUVEC + PBMC chips. **A–K,** Normalized TEER over time in HUVEC-only (left) and HUVEC + PBMC (right) chips treated with the indicated compound at a low (red) and a high (green) concentration. Panels are ordered by effect: TEER below 0.8 of control at endpoint in both chip types (A,B), in HUVEC + PBMC chips only (C,D) or at neither (E–K). TEER was recorded for 24 h and normalized to each chip’s initial reading after treatment. Lines show the mean of three technical replicates (chips) per condition ± s.e.m. PBMCs from a single donor with a strong response to multiple TLR agonists were used. All compounds were tested in the same experiment as Supplementary Fig. 2, and the control (black) is shared across panels. Daclizumab is shown in Fig. 3 and Supplementary Fig. 2. No statistical testing was performed.

**Supplementary Fig. 4.**
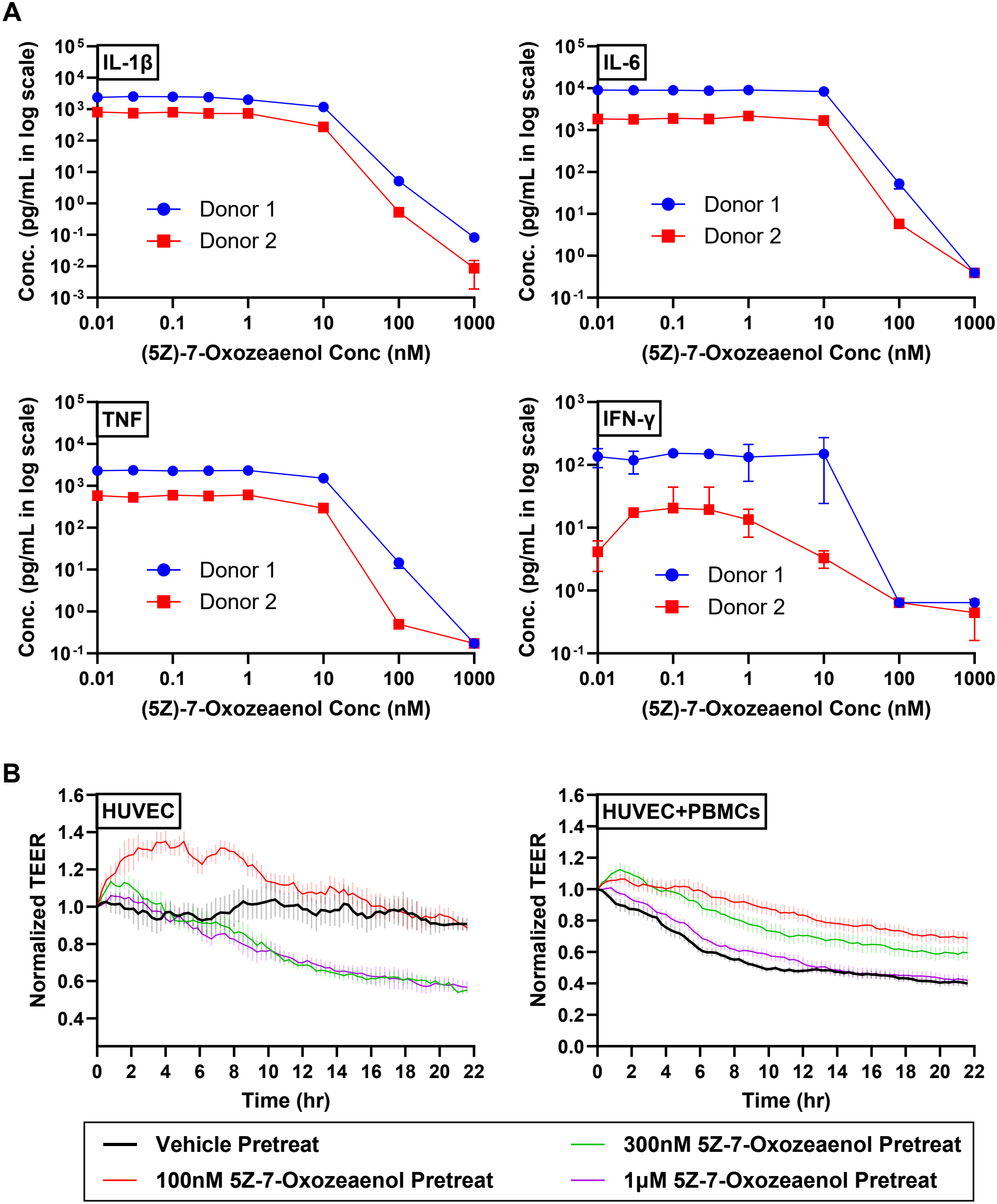
Concentration selection for the TAK1 inhibitor. **A,** IL-1β, IL-6, TNF-α and IFN-γ in supernatants of PBMCs from two donors stimulated with 1 µg/mL LPS for 24 h after 45 min pretreatment with (5Z)-7-oxozeaenol (0.01–1,000 nM). Symbols show the mean of two technical replicates per donor from one experiment, and error bars show the range. **B,** Normalized TEER over time of HUVEC-only chips (left) and HUVEC + PBMC chips (right) treated with 10 µg/mL daclizumab after 45 min pretreatment with vehicle (DMSO) or the TAK1 inhibitor (100 nM, 300 nM or 1 µM). TEER was normalized to each chip’s initial reading after treatment. Lines show mean ± s.e.m. (HUVEC only, n = 4 chips; HUVEC + PBMC, n = 12 chips from four PBMC donors, three chips per donor).

**Supplementary Table 1.**
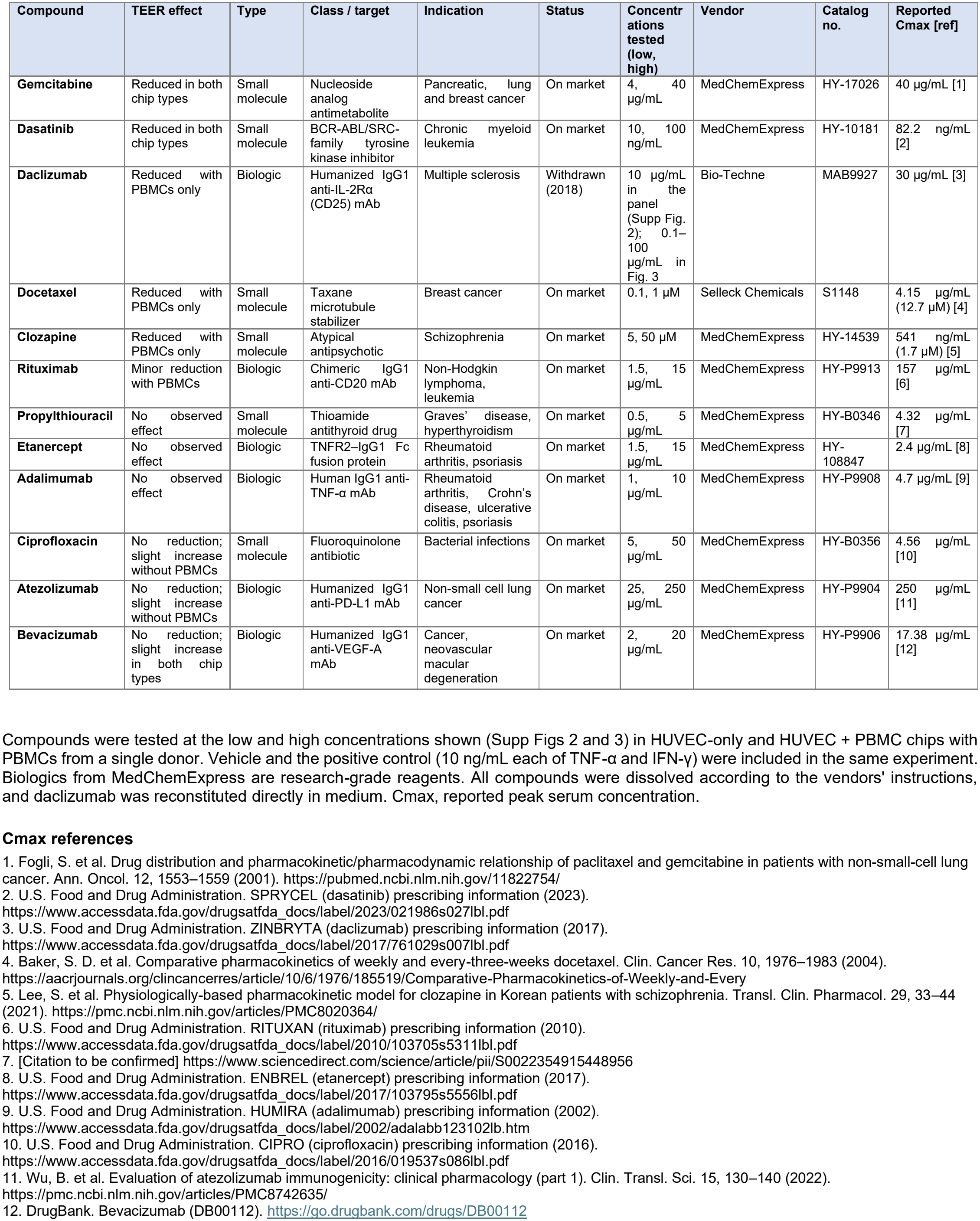
Compounds in the vasculitis-associated panel, with concentrations and sources.

| **Compound** | **TEER effect** | **Type** | **Class / target** | **Indication** | **Status** | **Concentrations tested (low, high)** | **Vendor** | **Catalog no.** | **Reported Cmax [ref]** |
|---|---|---|---|---|---|---|---|---|---|
| **Gemcitabine** | Reduced in both chip types | Small molecule | Nucleoside analog antimetabolite | Pancreatic, lung and breast cancer | On market | 4, 40 µg/mL | MedChemExpress | HY-17026 | 40 µg/mL [1] |
| **Dasatinib** | Reduced in both chip types | Small molecule | BCR-ABL/SRC-family tyrosine kinase inhibitor | Chronic myeloid leukemia | On market | 10, 100 ng/mL | MedChemExpress | HY-10181 | 82.2 ng/mL [2] |
| **Daclizumab** | Reduced with PBMCs only | Biologic | Humanized IgG1 anti-IL-2Rα (CD25) mAb | Multiple sclerosis | Withdrawn (2018) | 10 µg/mL in the panel (Supp Fig. 2); 0.1–100 µg/mL in Fig. 3 | Bio-Techne | MAB9927 | 30 µg/mL [3] |
| **Docetaxel** | Reduced with PBMCs only | Small molecule | Taxane microtubule stabilizer | Breast cancer | On market | 0.1, 1 µM | Selleck Chemicals | S1148 | 4.15 µg/mL (12.7 µM) [4] |
| **Clozapine** | Reduced with PBMCs only | Small molecule | Atypical antipsychotic | Schizophrenia | On market | 5, 50 µM | MedChemExpress | HY-14539 | 541 ng/mL (1.7 µM) [5] |
| **Rituximab** | Minor reduction with PBMCs | Biologic | Chimeric IgG1 anti-CD20 mAb | Non-Hodgkin lymphoma, leukemia | On market | 1.5, 15 µg/mL | MedChemExpress | HY-P9913 | 157 µg/mL [6] |
| **Propylthiouracil** | No observed effect | Small molecule | Thioamide antithyroid drug | Graves’ disease, hyperthyroidism | On market | 0.5, 5 µg/mL | MedChemExpress | HY-B0346 | 4.32 µg/mL [7] |
| **Etanercept** | No observed effect | Biologic | TNFR2–IgG1 Fc fusion protein | Rheumatoid arthritis, psoriasis | On market | 1.5, 15 µg/mL | MedChemExpress | HY-108847 | 2.4 µg/mL [8] |
| **Adalimumab** | No observed effect | Biologic | Human IgG1 anti-TNF-α mAb | Rheumatoid arthritis, Crohn’s disease, ulcerative colitis, psoriasis | On market | 1, 10 µg/mL | MedChemExpress | HY-P9908 | 4.7 µg/mL [9] |
| **Ciprofloxacin** | No reduction; slight increase without PBMCs | Small molecule | Fluoroquinolone antibiotic | Bacterial infections | On market | 5, 50 µg/mL | MedChemExpress | HY-B0356 | 4.56 µg/mL [10] |
| **Atezolizumab** | No reduction; slight increase without PBMCs | Biologic | Humanized IgG1 anti-PD-L1 mAb | Non-small cell lung cancer | On market | 25, 250 µg/mL | MedChemExpress | HY-P9904 | 250 µg/mL [11] |
| **Bevacizumab** | No reduction; slight increase in both chip types | Biologic | Humanized IgG1 anti-VEGF-A mAb | Cancer, neovascular macular degeneration | On market | 2, 20 µg/mL | MedChemExpress | HY-P9906 | 17.38 µg/mL [12] |

Compounds were tested at the low and high concentrations shown (Supp Figs 2 and 3) in HUVEC-only and HUVEC + PBMC chips with PBMCs from a single donor. Vehicle and the positive control (10 ng/mL each of TNF-α and IFN-γ) were included in the same experiment. Biologics from MedChemExpress are research-grade reagents. All compounds were dissolved according to the vendors' instructions, and daclizumab was reconstituted directly in medium. Cmax, reported peak serum concentration.
**Cmax references**
1. Fogli, S. et al. Drug distribution and pharmacokinetic/pharmacodynamic relationship of paclitaxel and gemcitabine in patients with non-small-cell lung cancer. Ann. Oncol. 12, 1553–1559 (2001). https://pubmed.ncbi.nlm.nih.gov/11822754/
2. U.S. Food and Drug Administration. SPRYCEL (dasatinib) prescribing information (2023). https://www.accessdata.fda.gov/drugsatfda\_docs/label/2023/021986s027lbl.pdf
3. U.S. Food and Drug Administration. ZINBRYTA (daclizumab) prescribing information (2017). https://www.accessdata.fda.gov/drugsatfda\_docs/label/2017/761029s007lbl.pdf
4. Baker, S. D. et al. Comparative pharmacokinetics of weekly and every-three-weeks docetaxel. Clin. Cancer Res. 10, 1976–1983 (2004). https://aacrjournals.org/clincancerres/article/10/6/1976/185519/Comparative-Pharmacokinetics-of-Weekly-and-Every
5. Lee, S. et al. Physiologically-based pharmacokinetic model for clozapine in Korean patients with schizophrenia. Transl. Clin. Pharmacol. 29, 33–44 (2021). https://pmc.ncbi.nlm.nih.gov/articles/PMC8020364/
6. U.S. Food and Drug Administration. RITUXAN (rituximab) prescribing information (2010). https://www.accessdata.fda.gov/drugsatfda\_docs/label/2010/103705s5311lbl.pdf
7. [Citation to be confirmed] https://www.sciencedirect.com/science/article/pii/S0022354915448956
8. U.S. Food and Drug Administration. ENBREL (etanercept) prescribing information (2017). https://www.accessdata.fda.gov/drugsatfda\_docs/label/2017/103795s5556lbl.pdf
9. U.S. Food and Drug Administration. HUMIRA (adalimumab) prescribing information (2002). https://www.accessdata.fda.gov/drugsatfda\_docs/label/2002/adalabb123102lb.htm
10. U.S. Food and Drug Administration. CIPRO (ciprofloxacin) prescribing information (2016). https://www.accessdata.fda.gov/drugsatfda\_docs/label/2016/019537s086lbl.pdf
11. Wu, B. et al. Evaluation of atezolizumab immunogenicity: clinical pharmacology (part 1). Clin. Transl. Sci. 15, 130–140 (2022). https://pmc.ncbi.nlm.nih.gov/articles/PMC8742635/
12. DrugBank. Bevacizumab (DB00112). https://go.drugbank.com/drugs/DB00112

